# An integrated MATLAB pipeline for standardized tDCS E-field analysis: From FEM modeling to volume- and surface-level metrics

**DOI:** 10.64898/2026.12.20.775600

**Authors:** Pablo Franco-Rosado, M. Amparo Callejón-Leblic, Sofia Rita Fernandes, Juan Francisco Martín-Rodríguez, Laura M. Roa, Pablo Mir, Javier Reina-Tosina

## Abstract

**Background:** Computational modeling of the electric field (E-field) induced by transcranial direct current stimulation (tDCS) is a valuable tool for investigating the high interindividual variability observed in response to this technique. Although modeling software such as SimNIBS, COMETS2 and ROAST has become standardized, the analysis and reporting of induced cortical E-fields still lack standardized methodologies. Recent recommendations advocate for combining volume-level and surface-level metrics and for considering both Whole-Brain and Region-of-Interest (ROI)-based approaches. However, no comprehensive tool currently operationalizes these recommendations within a unified workflow.

**Objective:** To develop and validate an integrated, SimNIBS-based MATLAB pipeline that encompasses FEM head model generation, NIBS simulation, and systematic extraction of a comprehensive suite of E-field metrics, adhering to established reporting recommendations.

**Methods:** The tool is organized into three sequential and modular components: (1) FEM Head Model Generation, supporting both charm (SimNIBS ≥4.0) and headreco (SimNIBS 3.2) pipelines, with optional FreeSurfer integration; (2) NIBS Simulation, enabling batch execution of user-defined montages across a cohort of head models; and (3) E-field Analysis, performing volume-level and surface-level analyses, each supporting ROI-based and Whole-Brain approaches. Metrics include E-field magnitude at multiple percentiles, volumetric focality indices, and surface-level norm, tangential and normal components. The pipeline was demonstrated on five subjects from the publicly available SimNIBS example dataset, comparing two bipolar montages (C3-Fp2 and P3-F3) within Brodmann area 4.

**Results:** The pipeline generated subject-specific models and enabled the systematic extraction of E-field metrics. Volume-level analysis revealed significant differences between montages at the 75th percentile of E-field norm (t(4) = −5.29, p = 0.006) and a trend at the 95th percentile (W = 0, p = 0.063). Surface-level analysis showed significant differences for the field norm (75th: t(4) = −7.43, p = 0.002; 95th: t(4) = −10.1, p < 0.001), its normal component (75th: t(4) = −6.74, p = 0.003; 95th: t(4) = −5.81, p = 0.004) and its tangential component (95th: t(4) = −5.33, p = 0.006), with the ipsilateral P3-F3 montage inducing greater field magnitude within the ROI than the contralateral C3-Fp2 montage.

**Conclusion:** This work introduces a novel, integrated computational pipeline that addresses a critical gap in the standardization of tDCS-induced E-field analysis. By complying with emerging reporting guidelines and providing a transparent, reproducible alternative to ad hoc, study-specific code, the tool offers a unified framework integrating head modeling, montage simulation and standardized post-processing. Its adoption may enhance the reproducibility and comparability of results and contribute to a more faithful characterization of the dose-response relationship in computational tDCS studies.

## Introduction

Computational modeling of the electric field (E-field) induced by transcranial direct current stimulation (tDCS) is a valuable method for elucidating the high interindividual variability reported in response to these techniques [1–6]. Using anatomical medical images such as magnetic resonance imaging (MRI), this approach enables the segmentation of head tissues and the estimation of the relationship between the injected current intensity (dose) and the resulting cortical E-field, opening the door to delve deeper into the multifactorial nature of this relationship [7–11]. Consequently, it constitutes a powerful tool for investigating and optimizing the dose-response relationship, a key aspect for the clinical application of tDCS [12–16].

The growing utility of this approach has led to the standardization of computational modeling software, such as SimNIBS, COMETS2 and ROAST [17–19]. However, the analysis of the induced E-field in the cortex still lacks standardized methodologies to ensure the reproducibility and robustness of findings across studies [20], [21]. Addressing this need, Van Hoornweder and colleagues have conducted a systematic review analyzing the primary methods for reporting E-field results in computational modeling studies of non-invasive neuromodulation techniques [20]. The findings of this study reveal a substantial impact of the choice of output metrics on the quantified E-field, which undermines its correlation with the recorded experimental response. Such findings led the authors to propose a series of recommendations to enhance the reproducibility of results and improve the fidelity of the dose-response relationship.

These recommendations focus on the selection of appropriate E-field output metrics tailored to each specific study, and highlight the necessity of combining volume-level and surface-level metrics for comprehensive result reporting. Furthermore, they emphasize that characterizing the dose-response relationship through a representative E-field measure is essential to ensure the reproducibility of experimental findings. This way, two principal analytical approaches are proposed: Whole-Brain [22], [23] and Region-of-Interest (ROI)-based analyses [24], [25], advocating for the use of a broad range of output metrics whenever feasible.

While these recommendations provide a valuable taxonomic framework, their effective adoption in practice requires computational tools that operationalize them within a standardized workflow. However, to the best of our knowledge, there is currently no tool that comprehensively addresses the modeling, simulation, and extraction of key E-field metrics according to these recommendations. Although considerable advances and improvements have been made in recent years to specialized software such as SimNIBS or ROAST, well-known in the Non-Invasive Brain Stimulation (NIBS) modelling field [26], there is still a lack of systematic E-field analysis pipelines which easily allow users to extract a broad range of E-field parameters based on specific design study requisites or comparison purposes. The availability of such tools is crucial to facilitate adherence to these recommendations within a structured workflow, ensuring not only the reproducibility of simulated results but also enabling a deeper investigation into the sources of heterogeneity that may modulate the E-field dose-response relationship.

With this purpose, the present work introduces a computational SimNIBS-based tool that delivers a structured workflow encompassing FEM head modeling, NIBS simulation, and the systematic extraction of a comprehensive suite of key E-field metrics. This includes both fundamental data representation dimensions, volume-level and surface-level, as well as the principal analytical approaches: Whole-Brain and ROI-based analyses. Designed to be both intuitive and flexible, the tool enables adherence to established reporting recommendations within a unified framework. As such, it represents a tangible step forward into the standardization of output metrics for computational NIBS modeling and contributes to a more accurate and faithful characterization of the dose-response relationship, hopefully aiding in the elucidation of the sources underlying interindividual variability.

## Methods

The Methods section is structured into four sequential subsections. The software architecture and computational workflow proposed in this work is presented in Section 2.1, followed by the description of its modular core components, as explained below.

### 2.1. Software Architecture and Computational Workflow

The tool is architecturally organized into three sequential and modular core components: 1) FEM Head Model Generation, 2) NIBS Simulation, and 3) E-field Analysis. The logical workflow of these modules is illustrated in Figure 1.

**Figure 1.**
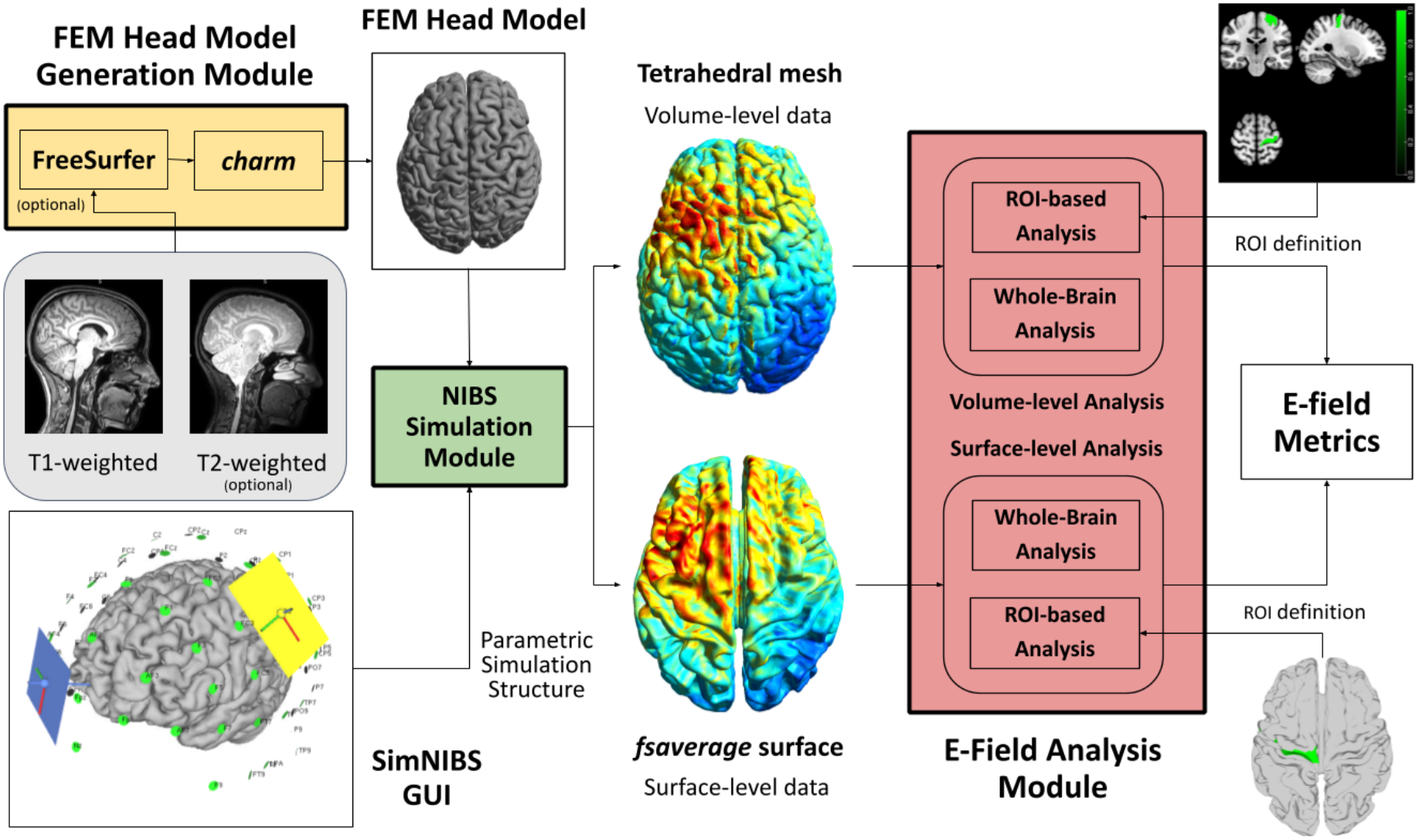
Schematic overview of the computational pipeline. The workflow is organized into three sequential modules. The FEM Head Model Generation module constructs subject-specific FEM head models from structural MRI images using SimNIBS’s *headreco* or *charm* pipelines, with optional FreeSurfer integration for enhanced cortical surface definition. The resulting FEM models comprise tetrahedral meshes. The NIBS Simulation module enables batch execution of stimulation protocols using parametric structures defined either via the SimNIBS GUI or programmatically in MATLAB, applying user-defined montages consistently across all head models. Finally, the E-field Analysis module performs quantitative assessment of induced E-fields through two complementary approaches: volume-level analysis (operating on tetrahedral mesh elements) and surface-level analysis (operating on *fsaverage* cortical vertices). Both modalities support ROI-based analyses with user-defined masks or atlas-based parcellations, as well as Whole-Brain analyses across the entire cortical domain. All extracted metrics adhere to established reporting recommendations [20].

The computational tool was developed in MATLAB R2025a (MathWorks, Natick, MA, USA) and built upon the SimNIBS platform, with compatibility maintained for versions 3.2 and 4.5. Both major FEM head modeling pipelines supported by SimNIBS (*charm* for versions ≥4.0 and *headreco* for version 3.2) are directly accessible through the workflow here developed. The pipeline additionally requires Statistical Parametric Mapping software (SPM12; Wellcome Trust Center for Neuroimaging, London, UK) for image binarization tasks. Furthermore, a CAT12 toolbox for SPM12 (CAT12, Jena University Hospital) is required if the *headreco* pipeline is selected. Optionally, FreeSurfer [27] can be combined with the *charm* pipeline to enhance cortical surface definition.

### 2.2. FEM Head Model Generation

This module allows the construction of subject-specific finite element head models from structural MRI data (T1-weighted, with optional T2-weighted) to be automatized (Supplementary Code, lines 18-27). It provides to the user a unified interface to execute the standard mesh generation pipelines from supported SimNIBS versions: specifically, the *headreco* algorithm from SimNIBS 3.2 and the *charm* pipeline from version 4.0 onward. Since SimNIBS 4.5 offers the option to utilize FreeSurfer-based cortical segmentation for enhanced surface definition, an auxiliary routine that systematically executes the FreeSurfer recon-all workflow on T1w images, which are pre-organized according to the tool’s specified directory structure, has been specifically developed in this module with this purpose. Upon completion, the module outputs and organizes all generated FEM models (*.msh* files) within a centralized project directory, ensuring standardized and automatized data handling for the subsequent module stages.

### 2.3. NIBS Simulation

The simulation module facilitates the batch execution of NIBS simulations across the generated head models (Supplementary Code, lines 30-39). It operates using parametric simulation structures native to SimNIBS. Users can define these structures either interactively via the SimNIBS graphical user interface (GUI) and export the configuration, or programmatically within MATLAB using the SimNIBS application programming interface. This design enables the systematic application of one or multiple user-defined stimulation montages to the entire cohort of FEM models created in the previous stage, thereby ensuring consistent simulation protocols across all subjects.

### 2.4. E-field Analysis

For every simulated montage, this module performs quantitative analysis of the induced E-field through two complementary sub-modules: ROI analysis and Whole-Brain analysis (Supplementary Code, lines 40-52). These sub-modules operate on E-field data organized at two distinct dimensional levels, the volume level (volumetric mesh elements) and the surface level (cortical surface vertices), as recommended by Van Hoornweder et al. [20]. Both analytical approaches are detailed in the following subsections, constituting, to the best of our knowledge, the first comprehensive implementation of a framework that complies with guidelines reported in the literature. Table 1 provides a summary of available E-field metrics across domains, explained in detail in the next subsections.

**Table 1.** Summary of data organization domains, available E-field metrics and computed parameters. For volume-level analysis, the E-field magnitude (normE) is reported at multiple percentiles (p50th to p99.999th). Volumetric focality indices (fv) are also provided for the corresponding percentile thresholds. For surface-level analysis, three E-field components are available: norm (normE), tangential component (Etangent), and normal component (Enormal); along with the same set of percentile values. All metrics are derived from simulated E-field distributions within each respective domain, and have been selected in accordance with the parameters reported in the systematic review conducted by Van Hoornweder et al. [20].

| **Data domain** | **Magnitude** | **E-field metrics** |  |
|---|---|---|---|
| Volume-level analysis | normE | p50th, p75th, p80th, p95th, p99th, p99.9th, p99.99th, p99.999th | Mean,<br>Median,<br>SD,<br>IQR |
|  |  | fv50, fv75, fv80, fv95, fv99, fv99.9, fv99.99, fv99.999 |  |
| Surface-level analysis | normE,<br>Etangent,<br>Enormal | p50th, p75th, p80th, p95th, p99th, p99.9th, p99.99th, p99.999th |  |

#### 2.4.1 Volume-Level Analysis

Volume-level E-field data are defined at each tetrahedral element of the FEM mesh. For ROI-based analysis [22], [23], [28], a spatial boundary must be defined. This is accomplished using a binary or probabilistic mask in NIfTI format, typically defined in Montreal Neurological Institute (MNI) standard space. Masks may correspond to geometric shapes [8], [29], [30] or anatomically defined cortical and subcortical structures [31–33]. The volume-level analysis module first binarizes probabilistic masks using SPM12, then transforms the mask into the individual subject’s native anatomical space using either SPM12’s coregistration utilities or the deformation fields computed during the *charm/headreco* pipeline. The native-space mask is subsequently projected onto the simulated FEM model, and a new volumetric sub-mesh comprising exclusively the tetrahedral elements whose centroids fall within the ROI mask is extracted for analysis.

For each ROI mesh, the tool calculates a comprehensive set of E-field metrics. Adhering to the reporting recommendations of Van Hoornweder et al. [20], it computes the E-field magnitude at key percentiles, specifically the 50th, 75th, 80th, 95th, 99th, 99.9th, 99.99th, and 99.999th percentiles, of the maximum E-field value within the ROI. Furthermore, the module calculates the volumetric focality [10], [24], [34] for the ROI at these same percentile thresholds, providing a quantitative measure of the spatial extent of stimulation within the ROI.

For a whole-brain volume-level analysis [35–37], the module performs an analogous extraction and calculation. Instead of a ROI mask, it automatically isolates the entire tetrahedral volume corresponding to the cortical gray matter from the simulated model and computes the same suite of percentile-based E-field metrics across this complete domain.

#### 2.4.2. Surface-Level Analysis

Surface-level analysis utilizes E-field data projected onto the *fsaverage* canonical cortical surface template from FreeSurfer. SimNIBS automatically exports the simulated E-field to this common coordinate space, providing four surface-specific vector components: the E-field norm, its tangential and normal components relative to the cortical surface, and the angle of incidence [38].

This module integrates three widely used cortical parcellations defined in *fsaverage* space: the Destrieux atlas [39], the Desikan-Killiany atlas [40], and the Human Connectome Project Multimodal Parcellation [41]. It automatically extracts and tabulates these abovementioned surface E-field parameters for every parcel within a selected atlas, enabling ROI-based analysis at the surface level [42–44]. The tool also supports the definition and analysis of composite ROIs formed by logically combining individual atlas parcels. To facilitate group-level analysis, the module aggregates data across subjects, computing and reporting the average, median, standard deviation, and interquartile range for each E-field parameter and simulation configuration.

Finally, a whole-brain surface-level analysis [24], [25], [45] is performed by loading and tabulating the global surface field metrics for each subject and simulation, without parcellation into anatomical subdivisions.

## Results

### 3.1 FEM Head Models

To demonstrate the application of the proposed tool, we conducted two concise comparative analyses of the E-field metrics (75th and 95th percentile) generated by different tDCS montages within target ROIs. A limited number of metrics and montages are used, which are intended to exemplify the functionality of the tool in a parsimonious manner, thereby avoiding an excessive number of comparisons not aligned with the purpose of this manuscript. These analyses address the two principal dimensions of E-field data organization: the volumetric and surface levels (Figure 1). With this purpose, T1-weighted images from the publicly available example dataset distributed with SimNIBS were utilized ([SimNIBS Datasets](https://simnibs.github.io/simnibs/build/html/dataset.html)). This dataset comprises a subset of five subjects from the cohort investigated by Lepping et al. [46]. Subject-specific models were generated using the “FEM Generation” module. The *charm* processing pipeline from SimNIBS version 4.5 was executed after cortical segmentation via FreeSurfer 7.3.2 for GM refinement, yielding models characterized by an average of 3.92 million elements, an element edge length of 1.77 mm, and a unit volume of 0.936 mm³.

Subsequently, tDCS stimulation montages were simulated using the “NIBS Simulation” module. Two bipolar electrode montages were designed using the SimNIBS graphical user interface (GUI): C3-Fp2 (contralateral) and P3-F3 (ipsilateral). These configuration settings were exported from SimNIBS GUI and simulated across all subjects within the example cohort.

Key parameters for modeling and simulation are provided in Supplementary Material S1. All simulations and analyses were performed on a personal computer running Ubuntu 24.04, equipped with an Intel Core i9-13900F processor and 64 GB of RAM, with a total computation time of 33 minutes.

### 3.2 E-field outcomes

#### 3.2.1 Volume-Level Analysis

For the volume-level analysis (Figure 2), the region corresponding to the upper limb area of the left hemisphere was selected as targeted ROI (MNI152(x,y,z) = (117,102,135); mean volume: 2520 mm³), according to the connectivity-based parcellation defined by the Brainnetome atlas [47]. This region anatomically corresponds to Brodmann area 4 (primary motor cortex, M1). This area was selected not only by its clinical relevance but also by its central role in neurophysiological investigations of tDCS-induced neuromodulation due to its capacity of assessing induced changes in cortical excitability through transcranial magnetic stimulation (TMS) evoked motor potentials [48–50]. E-field metrics generated by the algorithm for C3-Fp2 are reported in the Supplementary Material (Supplementary Material S2, Table S1).

**Figure 2.**
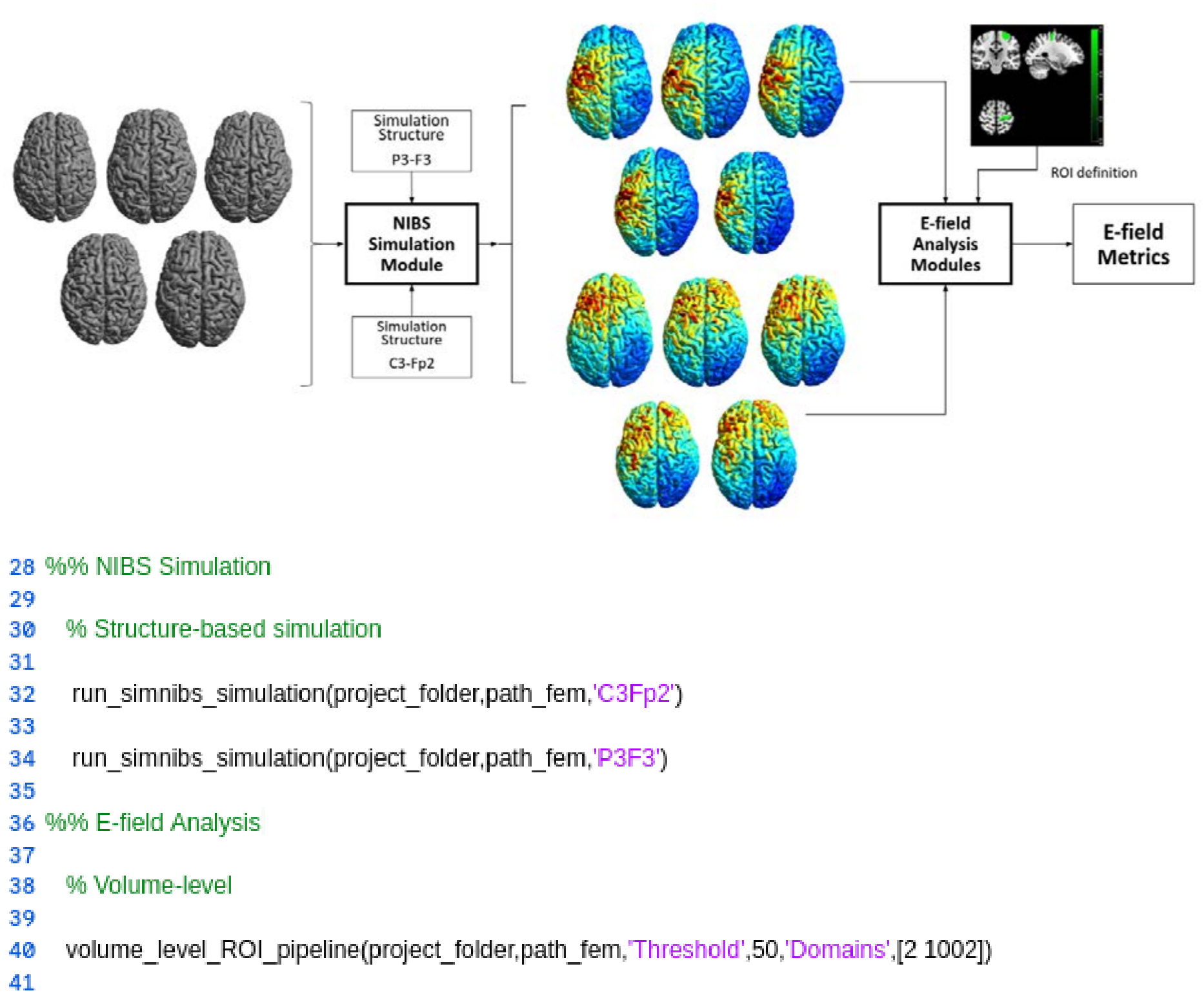
**(top)** Schematic representation of the integrated computational pipeline illustrating the workflow from simulation settings to E-field metric extraction, specifically for volume-level analysis. The diagram shows the two stimulation montages analyzed (C3-Fp2 and P3-F3) alongside the structural input data (FEM tetrahedral models) and ROI definition (Brodmann Area 4) that feed into the simulation and analysis modules. The E-field results (E-field norm) are processed through the analysis modules, which generate the final output metrics. Abbreviations: HD-tDCS, high-definition transcranial direct current stimulation; ROI, region of interest; NIBS, non-invasive brain stimulation; FEM, finite element model. **(down)** Example code snippet illustrating the execution of the referred modules in top figure 2. The script sequentially calls the ‘NIBS Simulation’ module for two stimulation montages (C3-Fp2 and P3-F3) using the *run_simnibs_simulation* function, followed by the volume-level ROI analysis via the *volume_level_ROI_pipeline* function. The latter accepts user-defined parameters including the probabilistic threshold (*Threshold*, set to 50) for the ROI mask and the tissue domains to be considered (*Domains*, specifying GM tetrahedral and triangles).

A comparative analysis of the E-field norm induced by the C3-Fp2 and P3-F3 montages within this target ROI was performed using paired-samples t-test and Wilcoxon signed-rank test. Although the tests revealed a statistically significant difference between the mean E-field magnitudes at the 75th percentile (t(4) = −5.29, p = 0.006) and a trend toward significance at the 95th percentile (W = 0, p = 0.063) (Figure 4a).

#### 3.2.2. Surface-Level Analysis

For the surface-level (Figure 3), ROI-based analysis, the target region was the aforementioned Brodmann area 4, as represented in the Human Connectome Project’s vertex-level cortical parcellation. The means of the E-field norm and its normal and tangential components [38] [42] induced by the C3-Fp2 and P3-F3 stimulation configurations were compared using paired-samples t-tests. E-field metrics generated by the algorithm for C3-Fp2 are reported in the Supplementary Material (Supplementary Material S2, Tables S2 to S4).

**Figure 3.**
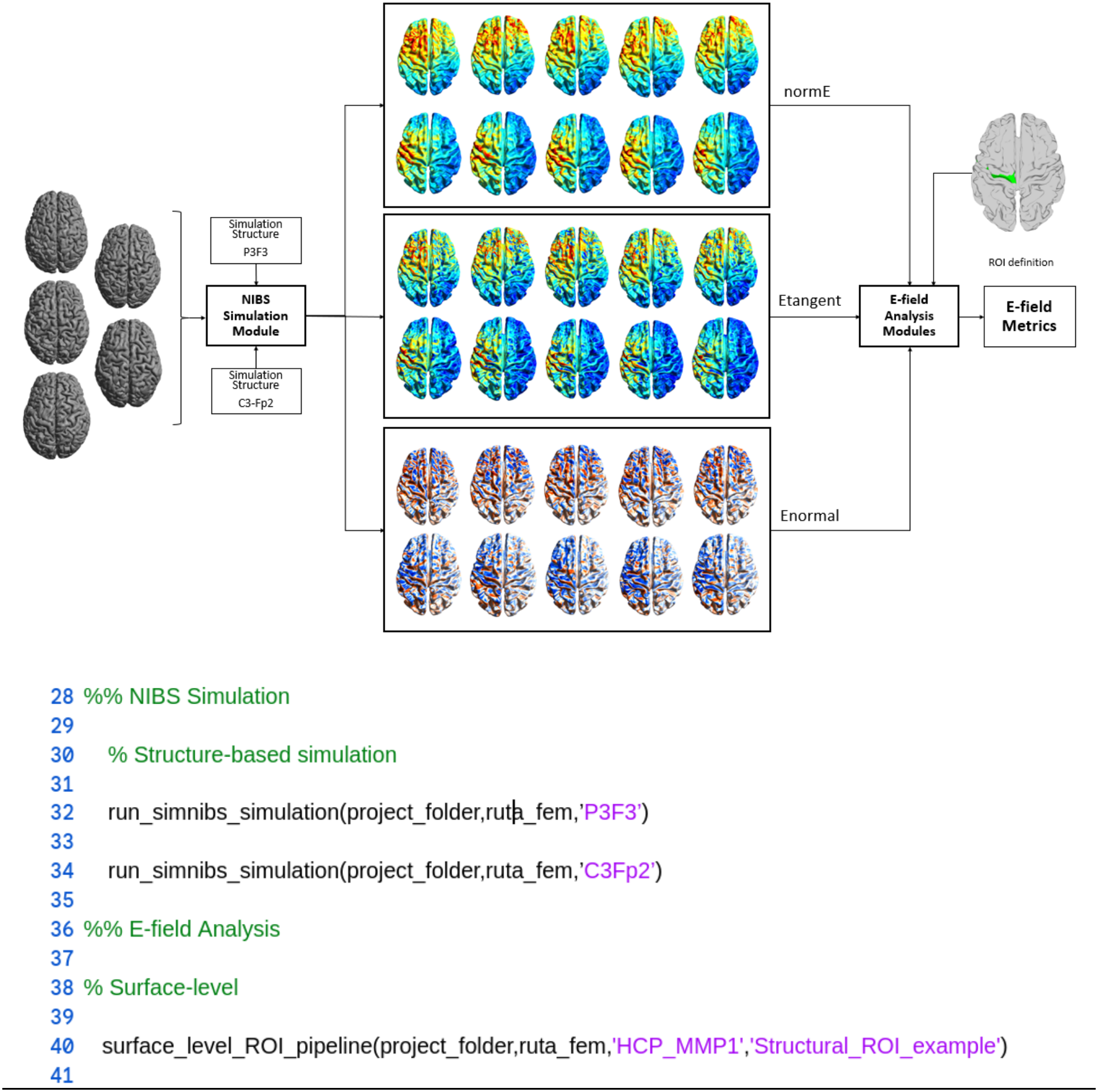
**(top)** Schematic representation of the integrated computational pipeline for surface-level analysis. The diagram illustrates the workflow from two stimulation montages (C3-Fp2 and P3-F3) and structural input data (FEM tetrahedral models) through ROI definition (Brodmann Area 4) to the simulation module (NIBS Simulation Module). The E-field results are processed through the analysis modules (E-field Analysis Modules), which extract the three characteristics surface-level metrics: electric field norm (normE), normal component (Enormal), and tangential component (Etangent). Abbreviations: NIBS, non-invasive brain stimulation; ROI, region of interest; FEM, finite element model. **(down)** MATLAB code snippet demonstrating the execution of the referred modules in top figure 3. The script initiates simulations for two stimulation montages (C3-Fp2 and P3-F3) through *run_simnibs_simulation*, followed by ROI-based metric extraction using *surface_level_ROI_pipeline* with parameters specifying the cortical atlas (HCP_MMP1) and the file name containing the structural ROI description (Brodmann Area 4).

Significant differences were found for both the field norm (75th percentile: t(4) = −7.43, p-value = 0.002; 95th percentile: t(4) = −10.1, p-value < 0.001; Figure 4b), its normal component (75th percentile: t(4) = −6.74, p-value = 0.003; 95th percentile: t (4) = −5.81, p-value = 0.004; Figure 4c) and its tangential component (75th percentile: t(4) = −1.81, p-value = 0.141; 95th percentile: t (4) = −5.33, p-value = 0.006; Figure 4d). The ipsilateral montage, P3-F3, induced a greater field magnitude within the ROI compared to the contralateral C3-Fp2 montage.

**Figure 4.**
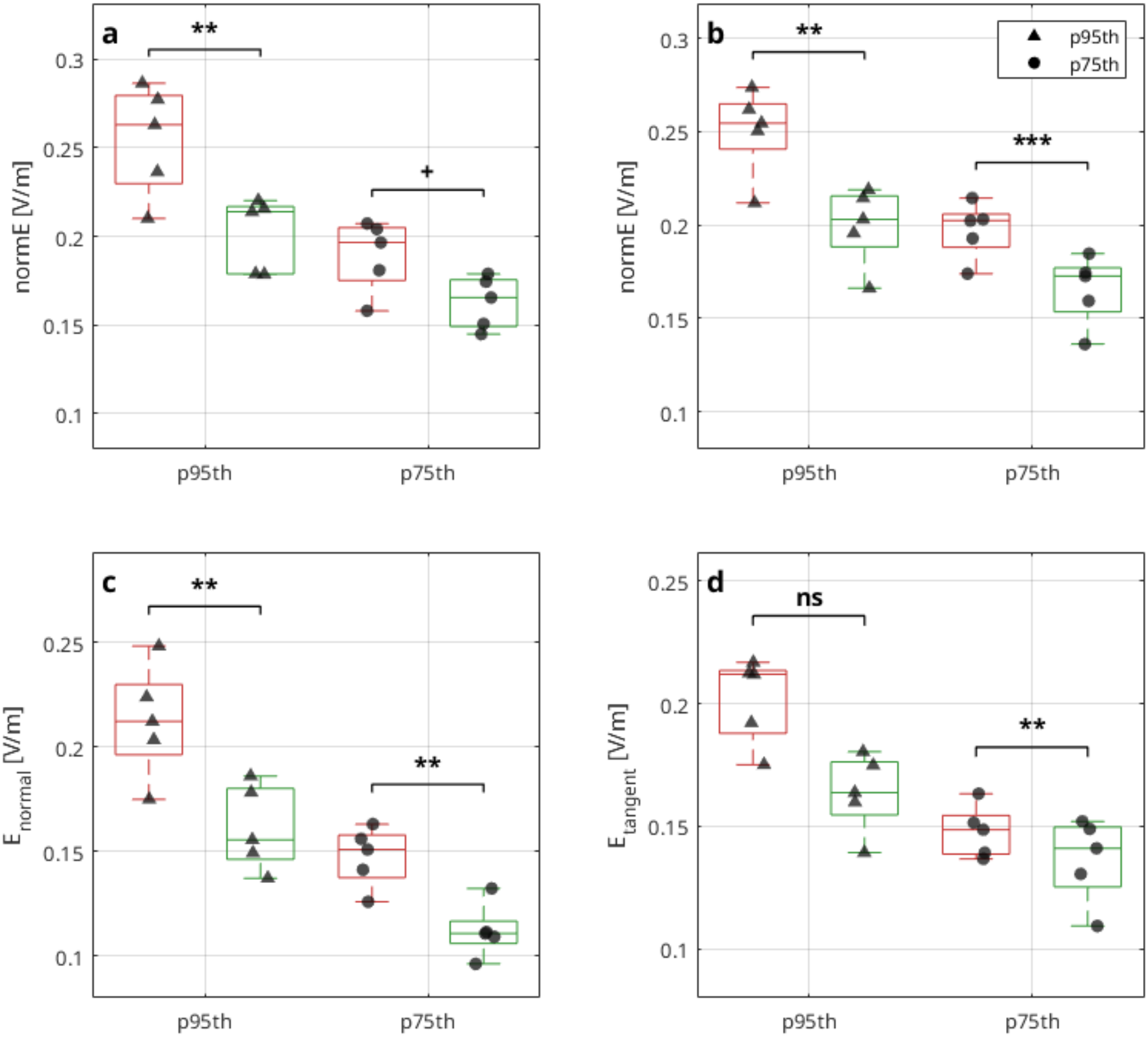
Comparison of ROI-based E-field metrics across stimulation montages. (a) Volume-level analysis for C3-Fp2 and P3-F3 montages: 75th (p75th) and 95th (p95th) percentiles of the E-field norm (normE; V/m). (b-d) Surface-level analysis for C3-Fp2 and P3-F3 montages: (b) E-field norm (normE; V/m), (c) absolute magnitude of the normal component (Enormal; V/m), (d) tangential component (Etangent; V/m). All values are expressed in V/m. Boxplots show the median, interquartile range, and range; individual data points are overlaid. The 75th and 95th percentiles are indicated by filled circles and triangles, respectively.

## Discussion

In this work, we introduce a MATLAB-based computational pipeline integrated seamlessly with SimNIBS’s resources to augment its core functionality for tDCS research. The pipeline provides a comprehensive solution encompassing FEM head modeling, tDCS montage simulation, and subsequent E-field analysis. Designed as a sequential and user-friendly workflow, it enables a systematic approach to computational tDCS modeling without requiring advanced programming expertise. Crucially, the tool is designed to adhere to tDCS modelling recommendations previously established in the literature [20]]. By implementing these guidelines, the proposed pipeline aims to provide both to the modeling and clinical community a valuable tool that facilitates E-field analysis and its comparison with experimental outcomes, thus hopefully enhancing the fidelity and interpretability of E-field dose-response relationships.

Based on an open and accessible dataset that ensures this reproducibility, the results presented in this work provide practical examples for extracting key metrics relevant to the analysis of the E-field induced by different tDCS montages within clinically and experimentally pertinent ROIs. Both the resulting E-field distributions and the magnitude of the extracted metrics are consistent with those reported in the existing literature [10], [22], [51], [52]. These results exemplify the tool’s capability to systematically extract key E-field metrics, offering a standardized and reproducible alternative to the opaque, study-specific custom codes often reported in the literature. While the tool is fully capable of performing Whole-Brain analyses, the current case studies focus on ROI-based analysis due to its greater potential for exploring dose-response correlations.

The proposed pipeline integrates free and open-source software (FreeSurfer, FSL) with proprietary, licensed software (MATLAB). It aligns with a growing SimNIBS-based ecosystem of specialized tools in the field, including TAP for TMS coil placement optimization [53], ACES for E-field metric extraction [54], ASH for the generation of realistic and individualized chronic stroke volume conduction head models [55], and the workflow developed by Goswami and colleagues for simulated TMS E-field analysis in non-human primates [56]. The presented tool also offers seamless interoperability within the MATLAB-based computational neuroscience ecosystem, including toolboxes such as FieldTrip-SimBio [57], Brainstorm [58] and CONN [59] thereby enabling the future development of integrated workflows that combine the tool with these, and others, widely adopted instruments.

However, a primary limitation of the proposed tool is its reliance on licensed software, an approach that diverges from recent fully open-source utilities like PlanTUS [60] and the TI-toolbox [61], intended for computational analysis of other non-invasive brain stimulation techniques. Although the motivations and advantages of developing a MATLAB-based workflow have been previously detailed, this choice may pose barriers for its implementation in non-specialized environments, particularly in the clinical context. Although MATLAB remains a widely adopted and deeply integrated computational environment in scientific research, further developments of the proposed pipeline would include migrating the code to other open-source environments such as Python. To maximize usability in non-specialized environments, future developments could embed the system within a GUI in order to facilitate its use by clinicians or personnel without knowledge of coding. Additionally, visualization and statistical tools could be integrated to expedite the display and analysis of simulated field distributions, along with mesh topology characterization tools, thus facilitating access to global and regional FEM model data.

## Conclusion

This study introduces a novel, integrated computational pipeline specifically designed to address a critical relevant gap in the standardization of tDCS-induced E-field analysis. By complying with emerging reporting guidelines, it offers a transparent and reproducible alternative to the ad hoc, study-specific code approach commonly employed in the literature. By providing a unified framework that integrates head modeling, montage simulation, and standardized post-processing E-field analysis, including whole-brain and ROI-based analysis for volume and surface-level data organization; this tool may lead to significant advancements in computational tDCS studies. By enhancing the reproducibility and comparability of results as well as the fidelity of simulated dose-response relationships, we hope that the adoption of the proposed pipeline also contributes to improve their clinical interpretability.

## Funding

The authors declare no actual or potential conflicts of interest. This work was supported by the Spanish Ministry of Science, Innovation and Universities (RTC2019-007150-1, PID2021-127034OA-I00, CNS2023-144790, PID2024-157499OA-C32), the Instituto de Salud Carlos III-Fondo Europeo de Desarrollo Regional (ISCIII-FEDER) (DTS25/00164, PI16/01575, PI18/01898, PI19/01576, PI20/00613, PI21/01875, PI22/01704, PI23/00512, PI25/01257), the Consejería de Economía, Innovación, Ciencia y Empleo de la Junta de Andalucía (CVI-02526, CTS-7685), the Consejería de Salud y Bienestar Social de la Junta de Andalucía (PI-0471-2013, PE-0210-2018, PI-0459-2018, PE-0186-2019 and PI-0046-2021), the Consejería de Salud y Consumo de la Junta de Andalucía (NEU-0005-2022), the Consejería de Transformación Económica, Industria, Conocimiento y Universidades de la Junta de Andalucía (PY20-00903, PY20-00896), the Sociedad Andaluza de Neurología, the Jacques and Gloria Gossweiler Foundation, the Fundación Alicia Koplowitz, and the Fundación Mutua Madrileña. PM is a member of the European Reference Network for Rare Neurological Diseases (project ID 739510). SR Fernandes is supported by FCT - Fundação para a Ciência e a Tecnología, I.P. under grant UID/00645/2025 (doi: 10.54499/UID/00645/2025) and UID/PRR/00645/2025 (doi: 10.54499/UID/PRR/00645/2025).

## Competing interests

PM has also received support for attending meetings and/or travel or honorarium for lecturing from AbbVie, Abbott, Allergan, Bial, Merz, UCB, and Zambon. The remaining authors declare that they have no relevant financial or non-financial interests to disclose.

## Acknowledgements

The authors would like to thank the “Asociación Universitaria Iberoamericana de Postgrado” (AUIP), as the supporting institution of the “Programa de Becas de Movilidad Académica de la AUIP”, for the mobility grant awarded to PFR, which made this work possible.

## Notes

### Competing Interest Statement

The authors have declared no competing interest.

